# Ultrastructure of blood vessels in the human dorsal root ganglion

**DOI:** 10.64898/2026.12.15.774357

**Authors:** Rainer V Haberberger, Chris Leigh, Adam Humenick, Christine Barry, Stephanie Shiers, Ishwarya Sankaranarayanan, Khadijah Mazhar, Andi Wangzhou, Theodore J Price, Dusan Matusica

## Abstract

**Background and Aims:** Dorsal root ganglia (DRG) contain the cell bodies of primary sensory neurons including nociceptors, which have a high metabolic demand met by a dense vascular network. In contrast to the vasculature of brain and spinal cord, DRG vessels lie outside the blood-brain barrier, and in rats and dogs show high permeability and contain fenestrations. Although human DRG are highly vascularized, their vascular ultrastructure has not been investigated so far.

**Methods:** We used data from single nucleus RNA sequencing, spatial transcriptomics in combination with multiple-labelling immunohistochemistry and transmission electron microscopy to define the structural and ultrastructural characteristics of the human DRG vasculature.

**Results:** Human DRG showed abundant vascular profiles. Multiple-labelling immunohistochemistry demonstrated the colocalization of the tight junction marker protein, claudin-5 (CLDN5) and the marker of diaphragms associated with fenestration and caveolae, plasmalemma vesicle associated protein (PLVAP), in most vessels of neuron-rich areas. Nerve-fibre rich areas had a significantly lower proportion of CLDN5/PLVAP positive vessels. Endothelium was positive for caveolin-1 and CD34 but showed reduced or absent occludin immunoreactivity. Transmission electron microscopy identified tight junctions, small vesicles and caveolae, whereas fenestrations could not be observed. Single cell nucleus sequencing data identified eight populations of vascular endothelial cells and confirmed the co-expression of CLDN5 and PLVAP and reduced or absent OCLN expression in vascular subpopulations.

**Interpretation:** Human DRG blood vessels possess tight junctions and caveolae whereas fenestrations appear to be rare or absent. The expression of PLVAP may reflect presence of caveolae in the vascular endothelium.

## Introduction

Dorsal root ganglia (DRG) house the cell bodies of primary sensory neurons that relay touch, proprioceptive, thermal and nociceptive information from the periphery to the central nervous system. Their dysfunction underlies conditions affecting hundreds of millions of people worldwide, including chronic pain conditions, diabetic neuropathy and chemotherapy-induced peripheral neuropathy ^1^. Positioned within the intervertebral foramina at the interface between the central and peripheral nervous systems, DRG are structurally and functionally distinct from other neural tissues, not least in the demands their neurons place on the local vascular supply. Neurons are among the most energetically expensive cell types in the body ^2^. Although energy consumption by sensory DRG neurons has not been directly measured, it is likely to be very high as proteins must be transported over large distances from the cell body to their peripheral and central terminals up to 1 m away ^3–5^. The unusually large cell volume of sensory neurons, combined with these transport requirements, imposes a correspondingly high demand for the synthesis and trafficking of proteins, carbohydrates and lipids. In addition, propagation of action potentials over such long distances adds a further substantial energetic burden ^6^. Consequently, meeting this demand requires a reliable oxygen supply, delivered through a dense vascular network that is particularly prominent in regions of high neuronal density ^7–9^.

The architecture of the DRG vasculature reflects its role in supplying neurons that, unlike those of the central nervous system, lie outside the protection of the blood-brain barrier (BBB) and are therefore directly exposed to blood-borne substances. Studies of vasculature of DRGs in different species including rats and dogs have shown that these vessels are unusually permeable, as intravenously injected tracers appear in perivascular spaces within minutes ^10–14^. In absence of a BBB, a blood-DRG barrier has been described in rats ^7, 15^ which is markedly more permeable than the BBB ^7, 15^ and is formed in part by tight junction proteins such as claudin-1 and -5, OCLN and tricellulin in blood vessels ^8, 16^.

Despite this molecular barrier apparatus, early ultrastructural studies in rats identified fenestrations in a subset of DRG capillaries ^17, 18^ and a more recent study in mice localised the plasmalemma vesicle associated protein (PLVAP), a marker of fenestrated endothelium, to a distinct population of PLVAP-positive veins and capillaries that is segregated from CLDN5-positive arterioles and arteries^19^.

Human DRG, like those of rodents, are highly vascularised and highly perfused ^20, 21^ yet their ultrastructure has never been characterised. This is a notable gap, given that recent studies have identified marked morphological and functional differences between human and rodent DRG neurons ^3, 22–27^, raising the possibility that the vasculature differs between species as well. Nevertheless, CLDN5 and PLVAP have been identified in mouse and human DRG where these proteins were detected in separate populations of blood vessels ^19^, but whether this reflects a conserved structural organisation of the human DRG vasculature remains unknown.

Here, we combined single nucleus RNA sequencing, spatial transcriptomics, multiple-labelling immunohistochemistry and transmission electron microscopy (TEM) to define the structural and ultrastructural characteristics of the vasculature in human DRG.

## 2. Methods

### 2.1 Human tissue

All human tissue procurement procedures were approved by the Institutional Review Boards at the University of Texas at Dallas. Human lumbar DRGs were procured from three organ donors through a collaboration with the Southwest Transplant Alliance. DRGs were recovered using a ventral approach as previously described ^28^. Donor medical history was provided by the Southwest Transplant Alliance and includes medical details from the donor’s family and hospital records. Donor demographics, medical history, and DRG level details are provided in Table 1. For DRGs that were used for histological studies, upon removal from the body, the DRGs were cut in half, placed in 4% paraformaldehyde (PFA) for 48 hours at 4°C, and then transferred to Phosphate Buffered Saline (PBS) and shipped on ice to the University of Adelaide in Australia for histological analyses. For DRGs used for RNA-seq methods are described below.

**Table 1.** Information associated with the tissue obtained from organ donors.

| Donor | Tissue | Gender | Age | Chronic pain |
|---|---|---|---|---|
| 1 | L4 DRG | Male | 49 | No |
| 2 | L4 DRG | Male | 58 | No |
| 3 | L5 DRG | Male | 66 | No |
| 4 | T4 DRG | Male | 34 | No |
| 5 | L2 DRG | Male | 38 | No |
| 6 | L1 DRG | Male | 18 | No |
| 7 | T10 DRG | Female | 34 | No |
| 8 | T9 DRG | Male | 54 | No |

### 2.2 Single-nucleus RNA Sequencing

We utilized a published human DRG single-nuclei dataset which identified 60 cell types-including 11 populations of vascular cells-from 92 cervical, thoracic, and lumbar DRG samples . The samples in that dataset consisted of 80 previously published samples^30–34^ and 12 additional samples^29^, all prepared with the 10x Genomics Chromium Single Cell Gene Expression Flex assay. Briefly, the dataset had been processed with the following steps^29^: 1) alignment of raw sequencing files using reference genome GRCh38 with 10x CellRanger to generate count matrices per sample, 2) ambient RNA correction with SoupX^35^, 3) doublet correction tool scDblFinder^36^, 4) clustering with the Seurat v5 workflow^37^ using default parameters and harmony integration^38^, 5) identification of cell types by evaluating expression of known marker genes^32^ as well as top enriched genes per cluster, and 6) subclustering to identify distinct populations within broad cell types. ^25^.

### 2.3 Spatial RNA Sequencing

We utilized a published 10x Visium human DRG dataset^33,34^ consisting of 16 samples from 3 donors with DPN and 3 donors with no history of diabetes. This dataset included manual annotations of spatial spots or barcodes containing neurons. The human DRG single-nuclei dataset’s count matrix and cell type labels were used the create a signature matrix and deconvolute the spatial data using Cell2location^39^. The q05 posterior distribution estimates were used as the cell type abundance scores per spatial spot and visualized as a representative slide as instructed in the Cell2location tutorial (cell2location.readthedocs.io). Observations on cell type abundance patterns across hDRG samples were made, and each cell type’s enrichment to neurons or the satellite envelope was quantified by dividing average abundance score in neuronal barcodes by average abundance score in other barcodes per sample. Using these ratios, a one-sided one-sample t-test for mean ratio > 1 was performed for each endothelial cell type to determine localization preference to the peri-neuronal space. Similarly, the expression of key genes - *CLDN5*, *OCLN*, and *PVALP*- was compared between neuronal spatial barcodes and other barcodes to determine whether the genes were enriched in the peri-neuronal space.

### 2.4 Multiple labelling immunohistochemistry (IHC)

The human DRGs were washed in PBS buffer and one half of the DRG was paraffin embedded (Paraplast, Leica) using an automatic paraffin embedding system (HistoPearl, Leica). Sections of 4 μM thickness were prepared and mounted on polyethylenimine (PEI)-coated slides for haematoxylin and eosin (H&E) staining and multiple-labelling immunohistochemistry. Slides were dried overnight, deparaffinized using xylene, decreasing concentrations of ethanol and rehydrated. Routine H&E staining was used to evaluate the quality of the tissue and subsequently a second set of sections was processed for immunohistochemistry.

For multiple-labelling immunohistochemistry (IHC), Tris/EDTA pH 9 was used for antigen retrieval, followed by washing in PBS and IHC. Before incubation with the combination of antisera for 48h at room temperature, unspecific binding sites were blocked using normal donkey serum. Incubation with primary antisera was followed by washing in PBS and 2h incubation with secondary antisera in combination with the nuclear stain 4′,6-diamidino-2-phenylindole (DAPI, Table 2). After an additional washing step in PBS, sections were covered with buffered glycerol pH 8.6, coverslipped and sealed. A minimum of three technical replicates from each of the DRGs were investigated for each combination of antisera.

**Table 2.** Primary, secondary antibodies and DAPI.

| Antigen | Host | Dilution | Supplier | RRID no |
|---|---|---|---|---|
| CD34 | Mouse, QBEN10 | 1:500 | Thermo Fisher | AB_11156010 |
| Claudin-5 | Mouse (4C3C2) | 1:50 | Thermo Fisher | AB_2533200 |
| Occludin | Rabbit | 1:100 | Thermo Fisher | AB_2533977 |
| Plasmalemma vesicle associated protein (PLVAP) | Rabbit | 1:100 | Thermo Fisher | AB_2645688 |
| Caveolin1 | Rabbit | 1:200 | Proteintech | AB_10732595 |
| α-smooth muscle actin | Mouse, clone 1A4 | 1:200 | Sigma | AB_2810994 |
| DAPI (4',6-diamidino-2-phenylindole) |  | 1:1000 | Invitrogen |  |
| Antigen | Host | Dilution | Supplier |  |
| Mouse IgG-CY3 | Donkey | 1:100 | Jackson |  |
| Rabbit IgG-CY3 | Donkey | 1:100 | Jackson |  |
| Rabbit IgG-CY5 | Donkey | 1:100 | Jackson |  |

The monoclonal CD34 antibody is directed against a human extracellular class II epitope. It was used as a pan-endothelial marker. Binding specificity of this pathology-grade antibody was validated by positive staining of Kaposi sarcoma. The CLDN5 monoclonal antibody has been shown CLDN5 in human and rat endothelium ^29^. The polyclonal occludin (OCLN) antiserum is directed against a protein containing the C-terminal 150 amino acid region of human OCLN. The polyclonal PLVAP pathology-grade antiserum is directed against a recombinant protein (amino acids 215-342) corresponding to human PLVAP. The caveolin-1 (CAV1) antiserum is a affinity purified polyclonal antiserum directed against recombinant human caveolin-1(amino acids 11-179) (Table 2). The monoclonal alpha-smooth muscle actin antibody is directed against the N-terminal synthetic decapeptide of α-smooth muscle actin.

Images for entire sections of human DRG were taken using a Slide Scanner (20x objective, Olympus VS200) and high-resolution images of regions of interest acquired using widefield and confocal microscopy (Zeiss LSM 880 Fast Airyscan, Leica Mica). Blood vessels that contain smooth muscle cells were termed as arterioles and blood vessels without smooth muscle layer as small vessels or microvessels.

### 2.5 Image analysis

Images for Dapi and CLDN5 and PLVAP immunoreactivities were taken from triple-labelled sections and immunoreactivities for all vascular profiles in the image determined and analysed via FIJI software. Areas within 20 μm of neuronal profiles were categorized as neuron-rich, areas outside of 20 μm as fibre-rich. Colocalisation of CLDN5 and PLVAP was determined for six donor DRGs with at least 50 vascular profiles per DRG analysed. Basic statistical analysis was performed using Prism software. Results are represented as mean ±SD. Significance was defined with p ≤ 0.05.

### 2.6 Electron microscopy

One half of a DRG was washed in PBS, postfixed in 10% formalin for 48h, washed and stored at 4°C until further processing. The tissue was cut into samples of about 1 mm^3^ in size, fixed in 2.5% glutaraldehyde in phosphate buffer, pH 7.4 at 4° C for 24h, washed in PBS and transferred into 2% aqueous osmium tetroxide solution for 1h. Then the samples were transferred to in graded series of ethanol for dehydration and embedded in TAAB epon araldite embedding medium at 60° C for 48h. Semi-thin sections were cut at a thickness of 500 nm and stained with 0.05% toluidine blue in borate buffer for 1 min. Ultrathin sections of 70-90 nm thickness were cut using a ultramicrotome (Leica), stained with 4% uranyl acetate and Reynolds lead citrate for 8 min and examined using an electron microscope (FEI Tecnai 120kV Spirit). An AMT Camera with AMT_V7.0.1 software was used for image acquisition. Two to three sections per donor DRG were investigated.

## 3. Results

### 3.1 Light microscopy of H&E-stained and semithin sections

H&E staining was used to assess tissue integrity and morphological preservation. The DRG specimens showed consistent overall structure with comparable tissue quality. Pericellular spaces between sensory neurons and surrounding glia that refer to tissue shrinkage were minimal. Human DRG sections showed a small number of larger blood vessels with an existing tunica media. The vessels were present outside of neuronal cell body accumulations and outside of nerve fibre bundles. Smaller blood vessels within the endoneural space between neuron-satellite glia complexes and fibre bundles were clearly identifiable (Fig. 1).

**Figure 1.**
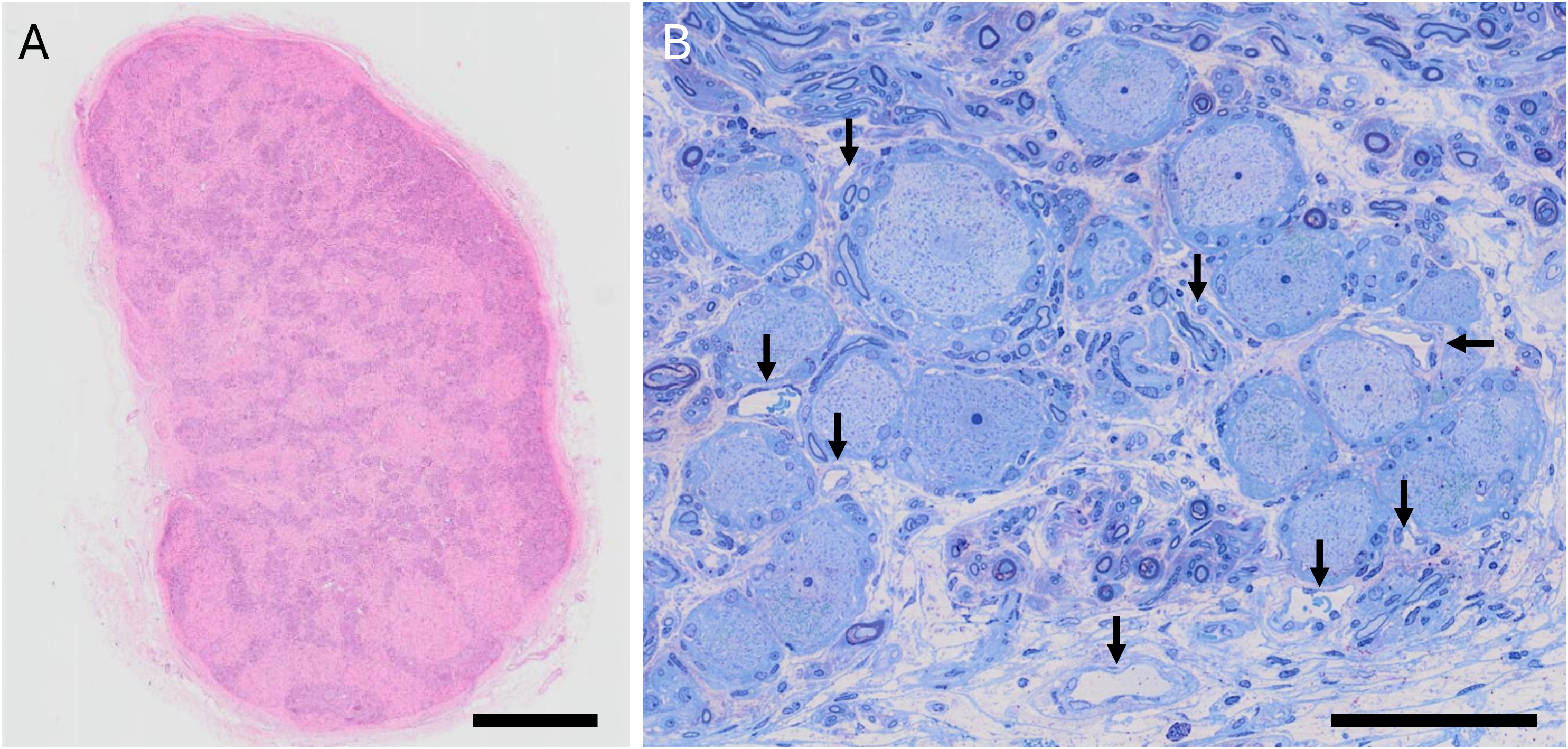
A H&E-stained section of a human DRG. Darker stained neuron-rich areas at the margins of the ganglion and scattered neuron-rich regions are present in more central parts of the ganglion. Bar = 1 mm, B. Toluidine-blue stained semithin section. Arrows indicate small blood vessels adjacent to neuron-satellite glia complexes and nerve fibre bundles. Bar = 100 μm.

In toluidine-blue stained semithin sections microvessels, with no visible smooth muscle layer were distributed throughout the endoneurial space with markedly higher numbers in regions that contained the cell bodies of sensory neurons compared to areas occupied by nerve fibre bundles. Direct contact between blood vessels and nerve cell bodies was not observed. The vasculature was consistently confined to the space surrounding neuron-satellite glia complexes (Fig. 1). The small blood vessels were surrounded by perivascular spaces of variable sizes which were substantially reduced or absent around vessels close to neuron-satellite glial complexes. The perivascular space was consistently bordered by thin and long extensions of thin telocyte-like cells ^30^.

### 3.2 Multiple labelling immunohistochemistry

To characterise the intra-ganglionic vasculature, antibodies directed against markers for tight junctions (CLDN5, OCLN) were applied alongside the marker for fenestrations, transcellular channels and caveolae PLVAP, ^31^. In addition, the pan-endothelial marker CD34 ^32^ and the marker for caveolae, CAV1 ^33^were used (Table 2). All incubations were performed using sections from five-six different donor DRGs.

Immunoreactivity for CD34 was present in the endothelium of all vascular profiles irrespective of their location within the ganglion (Fig. 2). CLDN5 immunoreactivity showed a similar distribution and was restricted to the vascular endothelium. Since the antibodies against CD34 and CLDN5 could not be combined, the presence of CLDN5 in CD34-positive vessels was demonstrated in consecutive sections. Double-labelling of CD34 and PLVAP further confirmed that PLVAP-immunoreactivity was present in CD34-positive vascular endothelium (Fig. 2). This suggests that CLDN5 and PLVAP are both present in the vasculature of human DRG. In addition, CAV1 was present in CLDN5-positive endothelium (Fig. 3), whereas immunoreactivity for the tight junction protein OCLN was absent in the majority of vascular endothelium and showed weak immunoreactivity in a subpopulation of vessels (Supp Fig. 2).

**Figure 2.**
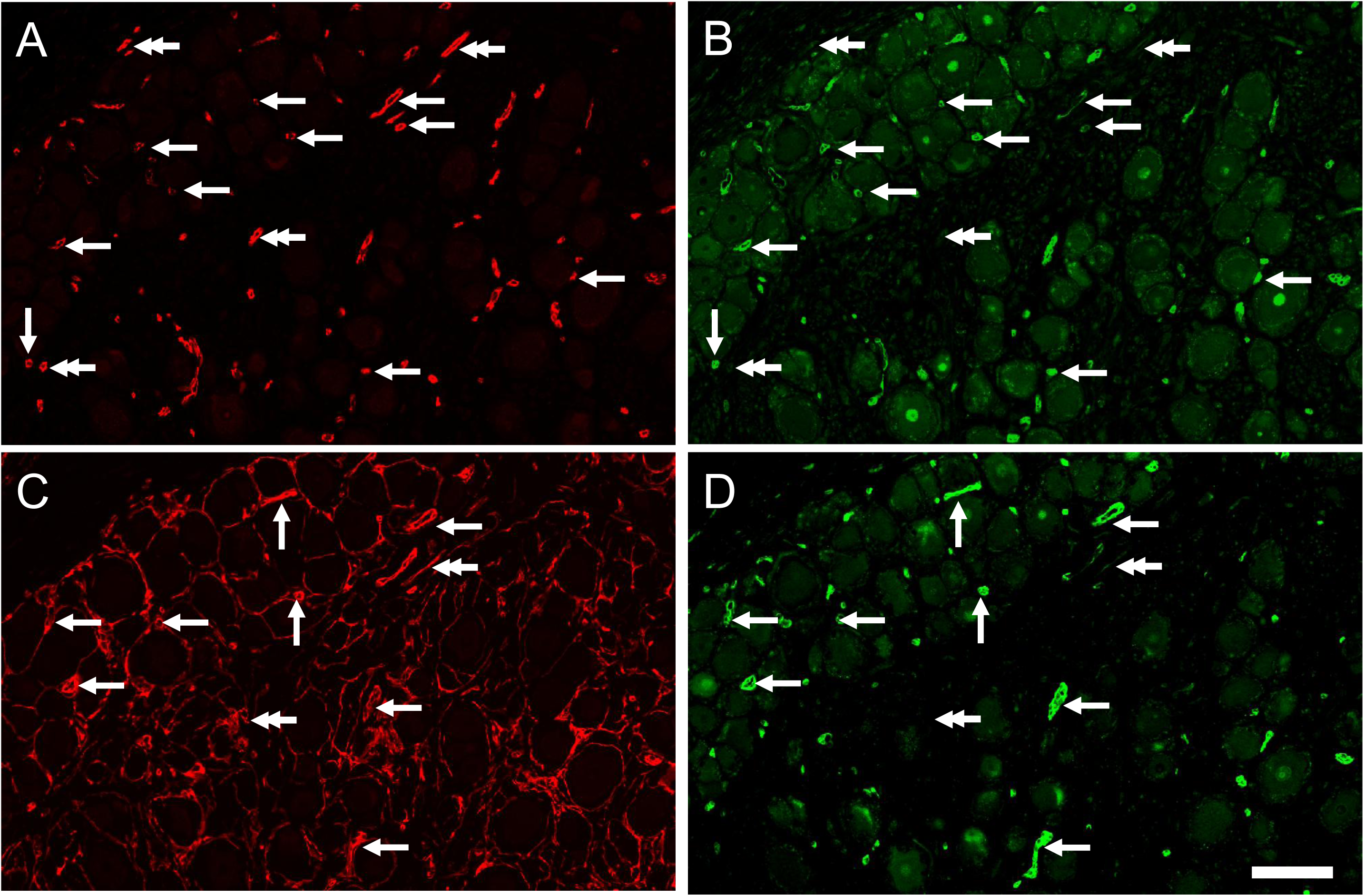
Double-labelling immunohistochemistry of human DRG sections. Immunoreactivity for CLDN5 (A), PLVAP (B) and CD34 (C) and PLVAP (D) in consecutive sections. The arrows indicate double labelled vascular profiles. CLDN5 and PLVAP as well as CD34 and PLVAP colocalised in vessels in the neuron-rich area whereas vascular profiles outside of nerve cell bodies showed CLDN5 and CD34 immunoreactivity without PLVAP staining. Bar = 100 μm.

**Figure 3.**
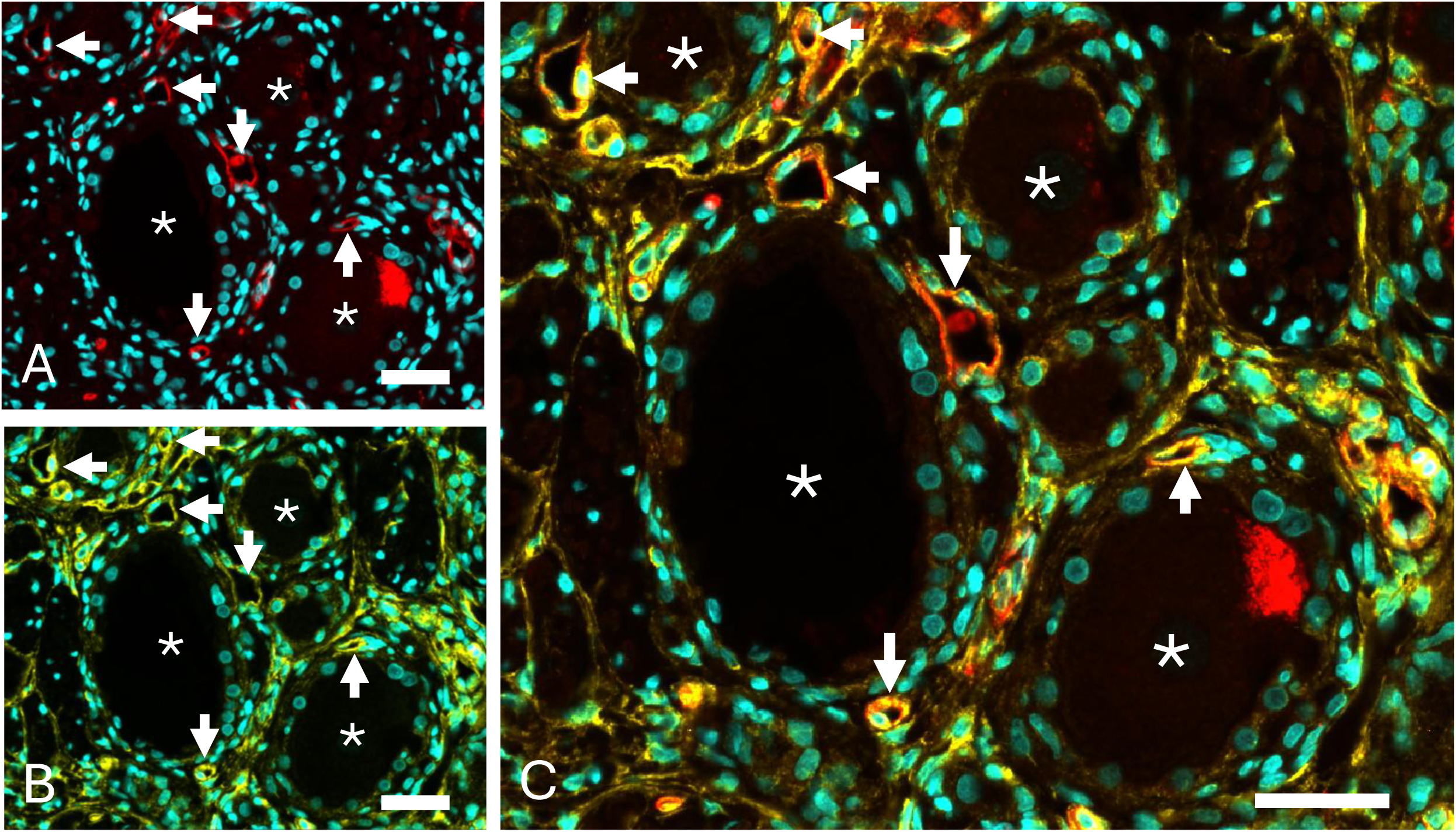
Double-labelling immunohistochemistry of human DRG sections. Immunoreactivity for CLDN5 (A) was present in endothelial cells of small blood vessels close to neuronal cell bodies (stars), and showed colocalization with CAV1 (B) immunoreactivity (arrows in A, B, C). The overlay in C shows the colocalization of CLDN5 and CAV1 in blood vessels of neuron-rich areas. Bars = 20 μm.

Immunoreactivities for CD34, caveolin and OCLN were also notable in cells outside of blood vessels. Immunoreactivity for CD34 and CAV1 was present in telocyte-like cells surrounding blood vessels and nerve fibre bundles ^30^ and in contrast to blood vessels, clear immunoreactivity for OCLN was present at the neuron-satellite glia interface in a subpopulation of sensory neurons (Supp. Fig. 2).

Comparison of the functionally different, neuron-rich and nerve fibre-rich areas, showed that both proteins, CLDN5 and PLVAP were present and in the majority of vessels colocalised (Fig. 4). To investigate the relative distribution and co-localisation of CLDN5 and PLVAP, 8940 vascular profiles from six donor DRGs were systematically analysed for the presence, and co-localization of CLDN5 and PLVAP. The intensity of the CLDN5 immunoreactivity was variable with a lower intensity in a subpopulation of PLVAP-positive vascular profiles in neuron-rich regions (Fig. 4). In neuron-rich regions most blood vessels (80±12 %) were positive for both CLDN5 and PVLAP, smaller proportions of vessels showed immunoreactivity for CLDN5 (16±12 %) or PLVAP (3.9±1.5 %) only. In nerve fibre-rich regions, the proportion of double-labelled vascular profiles was significantly lower (59±13 %), whereas the proportion of CLDN5 positive vascular profiles lacking PLVAP-immunoreactivity was higher (41±13 %). Vascular profiles immunoreactive for PLVAP only were virtually absent in nerve fibre-rich areas (0.072±0.12 %, Fig. 4).

**Figure 4.**
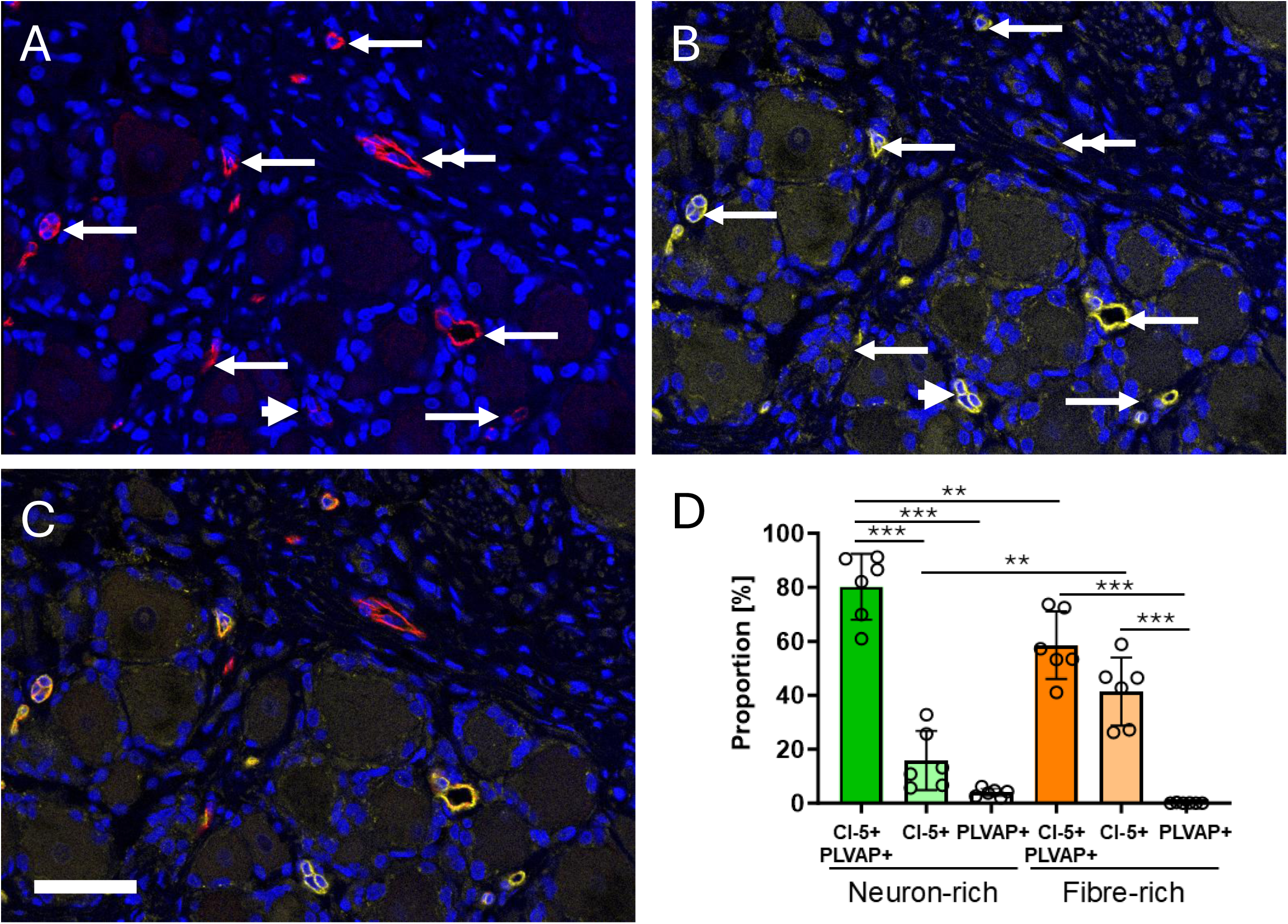
Confocal images, multiple labelling immunohistochemistry of small vessels in a human DRG. CLDN5 immunoreactivity (A) colocalised with immunoreactivity for PLVAP (B) was present in most vascular profiles (arrows in A, B). Blood vessels in fibre-rich areas showed CLDN5 immunoreactivity only (double arrowheads A, B) and a small number was immunoreactive for PLVAP but not CLDN5 (arrowhead in A, B), the overlay image is shown in C. Bar = 50 μm. D. Proportion of vascular profiles that contain CLDN5 (Cl-5) with or without immunoreactivity for PLVAP in neuron-rich and fibre-rich regions of human DRGs (n = 6 donors, One-way ANOVA, * = p ≤ 0.05, ** = p ≤ 0.01, *** = p ≤ 0.001.

### 3.3 Electron microscopy

Transmission electron microscopy (TEM) was employed to provide insight into ultrastructural features of DRG blood vessels such as cell contacts, extracellular matrix composition, presence of caveolae, basal laminae and perivascular spaces. The overall quality of donor tissue was consistently adequate for ultrastructural analysis. Cell membranes and organelles including nuclei, nucleoli, the rough endoplasmic reticulum, (rER) and associated Nissl granules were preserved across specimen. Mitochondria within neuronal somata but not in other cell types such as satellite cells showed signs of disintegration. Finer structures such as basal laminae, intracellular vesicles and nuclear pores were reliably resolved.

The basic vascular ultrastructure was consistent across ganglia, comprising a single layer endothelium with or without associated pericyte processes. A minority of vessels contained one or two layers of smooth muscle, separated from the endothelium by a basal lamina.

The vast majority of vessels comprised of a single layer of vascular endothelium that was separated from pericyte processes or the surrounding perivascular space by a basal lamina (Fig 5.). In a subset of vessels, the basal lamina of vessels was multiplied or split ^34^ to enclose pericyte processes (Suppl Fig. 3). The microvessels were regularly surrounded by a perivascular space of variable diameter filled with loosely arranged bundles of collagen fibres which was typically bordered by the elongated processes of telocytes (Fig. 5). Endoneural clefts ^35^ were consistently identified in the endoneural space between blood vessel and neuron-satellite complexes.

**Figure 5.**
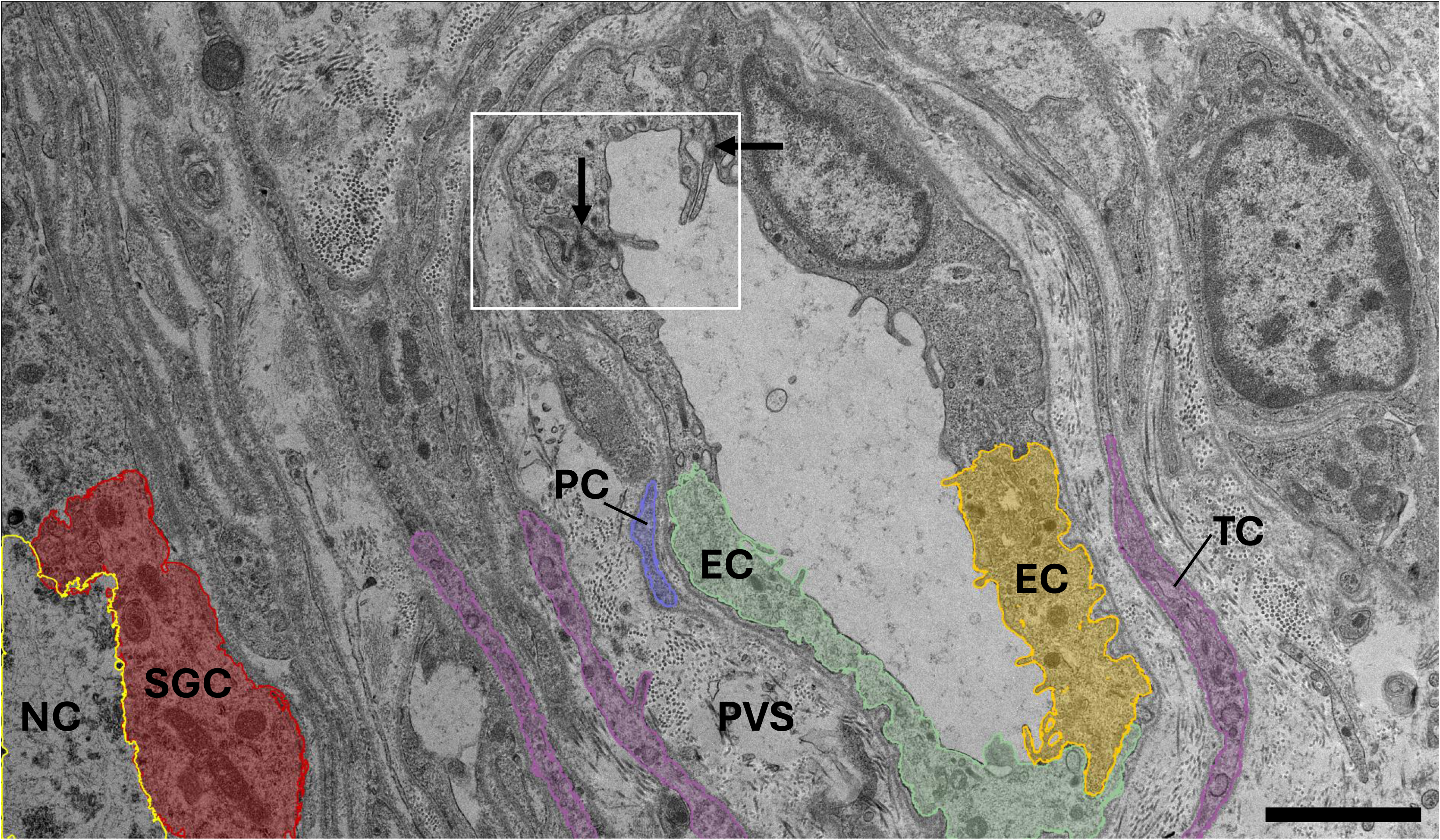
Electron microscopy of a human DRG. The partly pseudo-coloured image shows a small blood vessel and the typical arrangement of adjacent structures. Small blood vessels consisted of a monolayer of endothelial cells (EC), connected by tight junctions (arrows) and associated pericyte processes (PC). Vessels were enveloped by a perivascular space (PVS) which was bordered by elongated processes of telocyte cells (TC). Endoneural clefts and cell processes were present between a vessel with its perivascular space and the satellite glia cell layer (SGC) next to the nerve cell soma (NC). Inset shown in figure 6. Bar = 2 μm

Endothelial cells contained a single nucleus with heterochromatin, mitochondria and rER. One or more endothelial luminal elongations or folds, approximately 100 nm in width and typically between 500 nm and 1.5 μm long projected into the vessel lumen. These marginal folds were consistently present adjacent to dense cell-cell contacts possessing the features of tight junctions. Tight junctions between endothelial cells were identified in all vessels examined, irrespective of location and calibre (Fig. 6). None of the vessels were observed in direct contact with satellite glia cells or neuronal somata and none of the vessels contained fenestrations. The distance between blood vessels and neuron-satellite glia complexes in the neuron-rich areas of the ganglion ranged between 2 and 8 μm.

**Figure 6.**
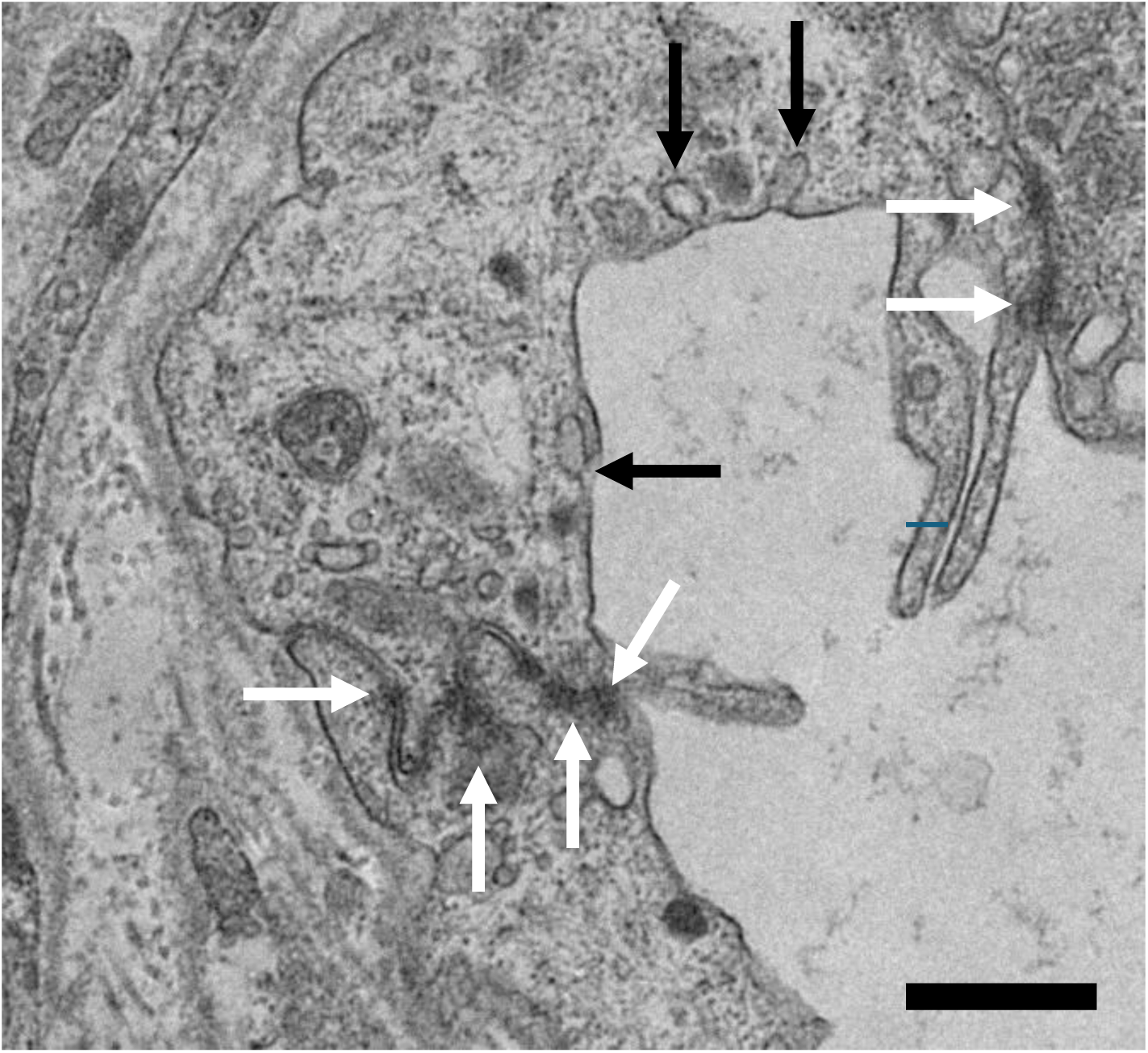
Higher magnification of the inset in figure 5. Endothelial cells in neuron-rich areas possessed caveolae-like structures (black arrows). Contacts between endothelial cells had the features of tight junctions (white arrows). Note the marginal folds adjacent to tight junctions. Bar = 500 nm.

Endothelial cells contained vesicles of different sizes, lysosomes, clathrin-coated vesicles and the luminal surface showed caveolae bearing thin membrane-like structures at the luminal openings. Vesicles of different sizes were present close to the luminal and abluminal cell membrane (Figs 6 and 7).

**Figure 7.**
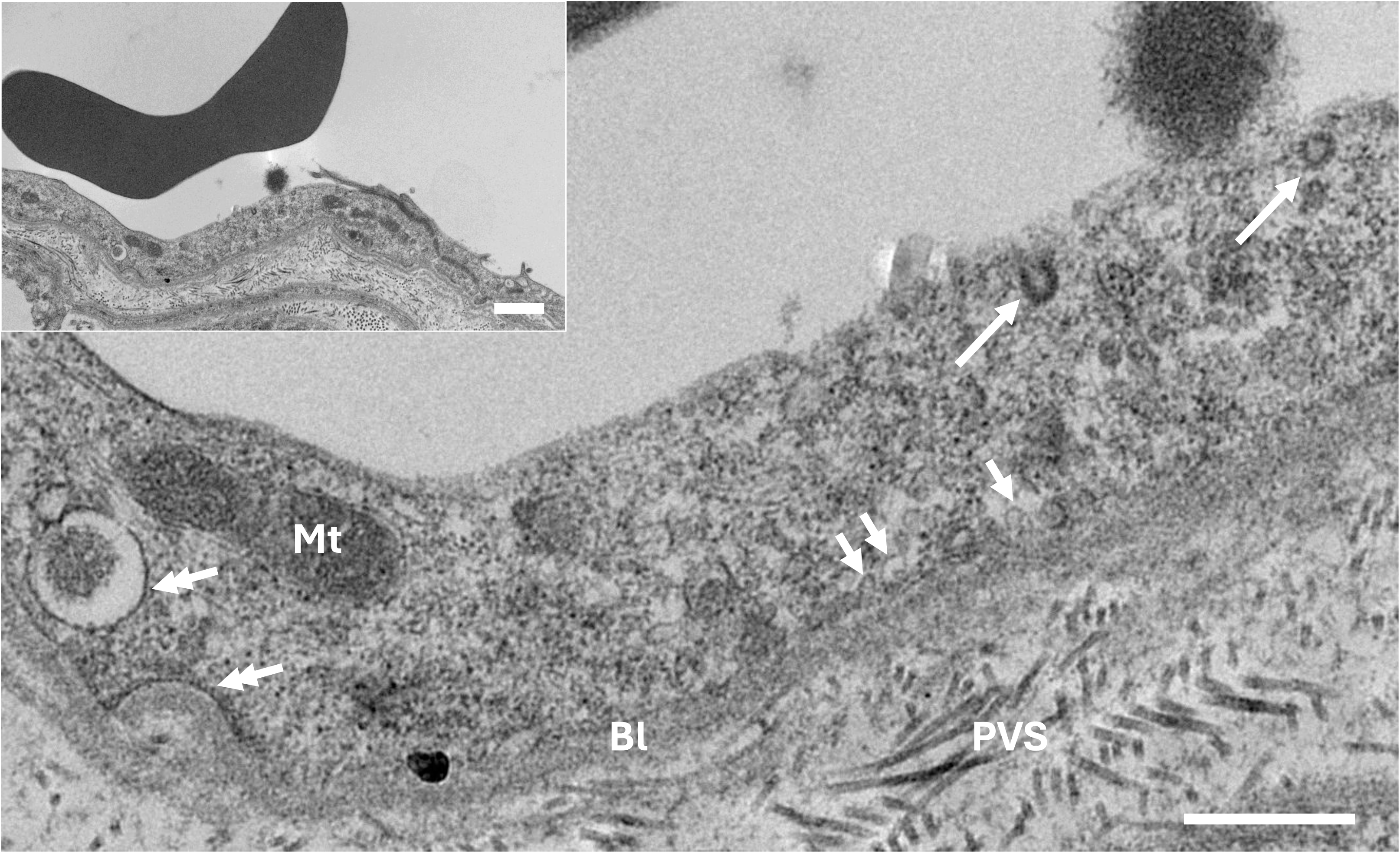
Electron microscopy of a human DRG. The image shows mitochondria (Mt) a basal lamina bordering the perivascular space (PVS) and the presence of vesicles of different sizes. Vesicles at the luminal membrane included clathrin-coated vesicles (arrows). Smaller (small arrows) and larger (double arrowhead) vesicles were also present at the abluminal membrane (small arrows) Bar = 500 nm. The inset shows a lower magnification with an erythrocyte in the lumen and a tight junction at the border between endothelial cells. Bar = 500 nm.

### 3.4 Single-nucleus RNA sequencing and spatial transcriptomics

The immunohistochemistry and electron microscopy data demonstrate the presence of tight junctions and of the tight junction protein CLDN5 in the endothelium of human DRG. Fenestrations could not be detected but the vast majority of vessels in neuron rich areas showed immunoreactivity for PLVAP. The PLVAP protein not only contributes to the formation of fenestrations but also caveolae ^31^. The presence of caveolae in vascular endothelium was demonstrated by caveolin-immunoreactivity was present in CLDN5-positive endothelium and the presence caveolae-like structures using TEM. Single nucleus sequencing data and spatial transcriptomics were used to compare the presence of the CLDN5, PLVAP, OCLN and CAV1 in vascular endothelium of different blood vessels in human DRG (Figs. 8, 9).

**Figure 8.**
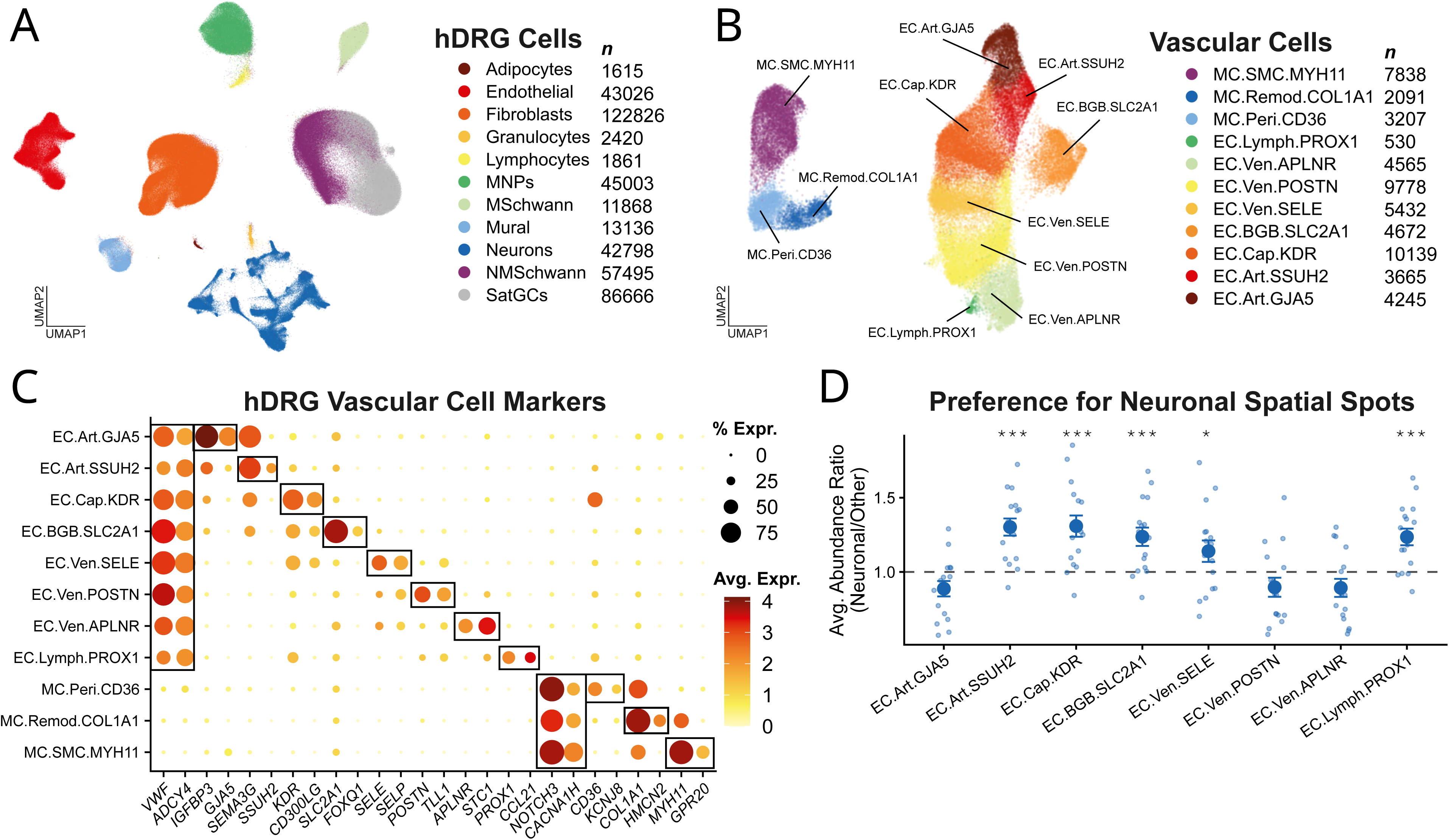
Transcriptomic characterization of human DRG vascular cells. A) Cell types identified in single-nuclei RNA-sequencing dataset of human DRG samples. Vascular cell types include a cluster of endothelial cells and a cluster of mural cells. B) Subclustering of vascular cells exhibited 8 populations of endothelial cells and 3 populations of mural cells. C) The 11 vascular cell populations had distinct transcriptomic expression patterns. Endothelial cell populations were enriched in shared markers along with markers that could be used to distinguish them and infer vasculature identity. Likewise, marker expression by mural cell populations were used to infer their identities. D) Abundance of endothelial cell types was estimated across spatial spots in a dataset of hDRG spatial RNA-sequencing. Shown here is the abundance in manually annotated spatial spots containing neuronal somata relative to their abundance in non-neuronal spots (showing mean ± SE with data points indicating individual samples (n = 16)). Cell types that preferentially localized to the peri-neuronal space are indicated (* = p < 0.05 and *** = p < 0.001 with a one-sided one-sample t-test for mean ratio > 1).

The analysis of single nucleus sequencing data predicted, based on marker genes, eight subgroups of endothelial cells and 3 subgroups of mural cells in human DRG. Endothelial cells were defined by enriched expression of van Willebrand factor (vWF). The subgroups of endothelial cells are associated with the subgroups: artery, arteriole, capillary, blood-ganglion-barrier, venule, vein POSTN, vein APLNR and lymph (Fig. 8). CLDN5, PLVAP mRNAs as well as CAV1 mRNA were present and co-expressed in vascular endothelium with only low expression levels of OCLN (Fig. 9). Analysis of spatial transcriptomics data further confirmed the co-expression of CLDN5 and PLVAP in vascular endothelium of vessels adjacent to neuronal cell bodies (Fig. 9)

**Figure 9.**
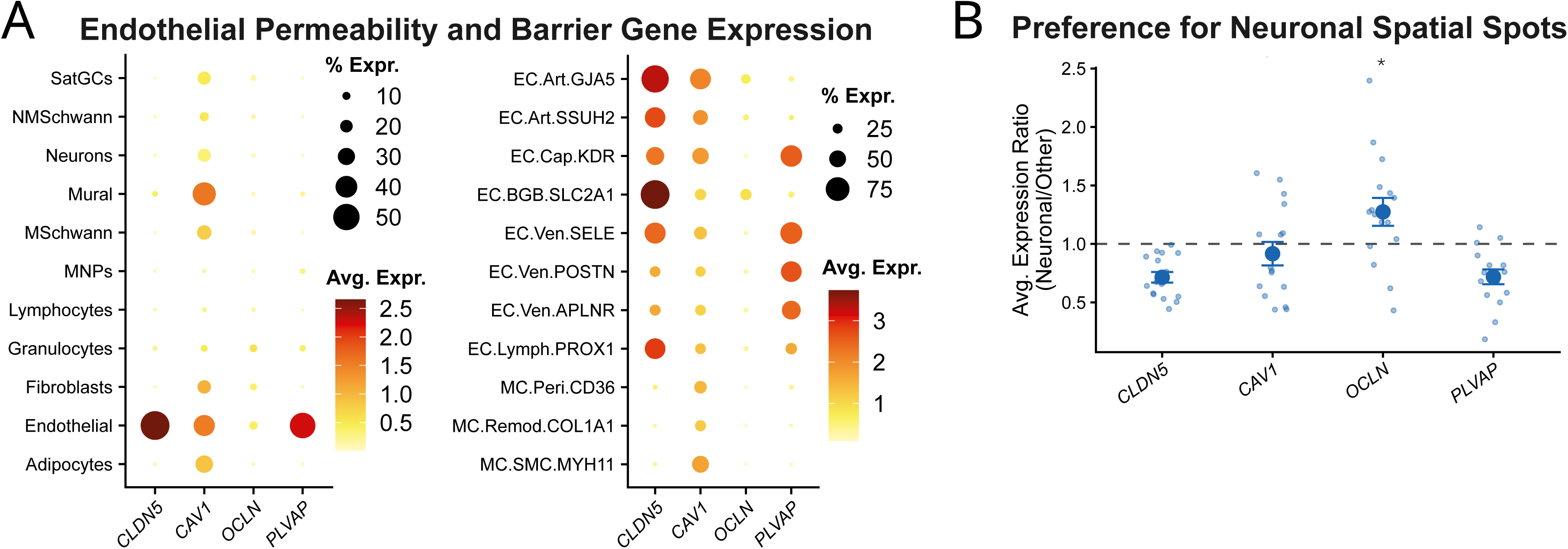
Expression of endothelial genes in human DRG. A) Expression of CLDN5, OCLN, CAV1, and PVALP – key genes that may indicate vascular permeability or barrier characteristics- in human DRG cell types (left) and vascular cell subtypes (right). B) Expression of the genes in spatial spots containing neuronal somata relative to other spots in human DRG spatial transcriptomics samples (showing mean ± SE with data points indicating individual samples (n = 16)). OCLN preferentially localized to the peri-neuronal space (* = p < 0.05 with a one-sided one-sample t-test for mean ratio > 1).

Endothelial cells of arterioles and endothelial cells expressing genes that are present in the blood-brain-barrier of the CNS were enriched in mRNA for the tight junction protein CLDN5 but CLDN5 was present in cells of all endothelial subgroups (Fig. 9). In contrast, another tight junction protein, occludin (OCLN), was absent or showed low level expression in a subpopulation of vessels. Immunoreactivity for OCLN was present at the border between neurons and satellite cells. Analysis of OCLN expression showed the presence of OCLN in perineuronal areas which supports the immunohistochemical data.

## 4. Discussion

The DRG emerges not merely as anatomical relay structure in between the PNS and CNS, but as an active driver of pathological sensory signalling, making it a compelling target for therapeutic intervention ^22–24, 30, 36^. Realising this therapeutic potential, however, requires a granular understanding of the cellular and molecular architecture of the human DRG, knowledge that has historically been constrained by the limitations of conventional immunohistochemical and ultrastructural approaches. While foundational, these approaches cannot fully resolve the transcriptional heterogeneity of DRG cell populations or the spatial relationships that govern their function ^3, 25–27^. The increasing availability of high-resolution spatial transcriptomics has begun to address this gap, enabling the in situ transcriptional profiling of individual DRG neurons and their supporting cells with spatial precision, and revealing cell-type-specific molecular signatures, including those of discrete nociceptor subpopulations that had previously eluded detection ^37, 38^. When integrated with quantitative transcriptomics and the structural detail revealed by multiplex immunohistochemistry and transmission electron microscopy, the combination of these platforms provides a uniquely powerful framework for validating molecular observations. By resolving ambiguities in cellular and molecular identity of the vasculature and its associated cellular constituents we can begin to advance the rational development of therapies targeting the DRG

The blood supply of DRG is critical for neuronal function and increasingly recognised as an active contributor to the pathophysiology of chronic pain. A recent study in mice provided evidence that intraganglionic angiogenesis and the structural organisation of small blood vessels can contribute to spontaneous pain production implicating the vasculature as a previously underappreciated component of pain signalling ^39^. Consistent with a nociception-related role of the vasculature, reduced DRG perfusion and mitochondrial dysfunction in the vascular endothelium within human DRGs have been identified in patients with Fabry’s disease, in whom neuropathic pain represents a major burden ^40^.

Blood vessels exhibit organ- or tissue-specific structural specialisations, particularly at the level of capillaries, reflecting the metabolic demand of tissues they supply. Based on early studies in rat DRGs, the vasculature of DRGs has been described as fenestrated; however, the ultrastructural characteristics of blood vessels in adult human DRG have remained largely undefined. Gorczyka et al. ^41^ investigated the vasculature of human fetal DRGs (17-24 weeks of gestation) using corrosion casts and scanning electron microscopy, describing a main axial artery of about 50 μm in diameter. We were unable to identify a vessel of comparable location and size in any of the ganglia examined in the present study. The largest intra-ganglionic vessels identified were a small number of arterioles with up to two layers of smooth muscle, embedded in endoneural connective tissue and located adjacent to neuron-rich regions.

Using a combination of multiple-labelling immunohistochemistry with single-cell nucleus sequencing and spatial transcriptomics data, we could identify the presence of the tight junction protein CLDN5 together with PLVAP, the marker of diaphragms associated with fenestration and caveolae, at the transcriptional and translational level. In addition, mRNA and immunoreactivity for the caveolae marker CAV1 was also present in small DRG vessels.

Analysis of tight junction proteins and fenestration-associated markers further supported our transcriptomic findings. Immunohistochemical detection of the tight junction proteins CLDN5 and OCLN, together with PLVAP, confirmed the patterns obtained with single nucleus sequencing. CLDN5 is the most enriched tight junction protein of the blood-brain barrier, forming a major structural component, and its dysfunction is linked to neurological and psychiatric disorders ^42^, whereas OCLN demonstrates a regulatory rather than structural role in tight junctions ^43^. In human samples, immunoreactivity for OCLN was identified in over two-thirds of brain microvessels, but less than a third of microvessels in neoplastic brain tissue, with links to brain oedema ^44^. In human DRG, the mRNAs and proteins for CLDN5 and PLVAP were co-expressed in different types of small blood vessels, whereas OCLN mRNA and immunoreactivity for the protein in the vasculature were present but very low (Figs. 1&2). The presence of CLDN5 alongside low or absent OCLN expression in small vessels is consistent, in part, with findings from rat DRGs ^9^. Presence of tight junction proteins is connected to the permeability of vessels. In rat DRGs, intravascular administration of fluorescent Evans-blue albumin showed regional differences in permeability, with leakage occurring predominantly in neuron soma-rich regions and no leakage in neuron fibre-rich regions. CLDN5 was detected in endothelium of both regions, whereas OCLN was restricted to the regions of high nerve fibre density ^9^. These findings suggest that OCLN may contribute to tight junction integrity, while CLDN5 alone may not be sufficient to maintain low permeability. This is supported by observations of Nitta et al. who demonstrated that in CLDN5-deficient mice, the loss of blood-brain barrier function is size selective, with blood vessels remaining permeable to small molecules (<800 Da) but not larger ones ^45^.

The presence and co-expression of CLDN5 and PLVAP in the microvasculature of neuron-rich regions observed in the present study contrasts with the distribution reported in mice where PLVAP and CLDN5 are clearly segregated to veins and arteries, respectively ^19^. This discrepancy points to potential species-specific differences in vascular organisation, with a more heterogeneous endothelial phenotype evident in human DRG supported by single nucleus sequencing and multiple labelling immunohistochemistry.

The PLVAP protein forms a diaphragm in fenestrations, caveolae and transcellular channels ^31^. Although PLVAP mRNA and protein were detected in human DRG microvessels, our ultrastructural investigations found no evidence of fenestrations in blood vessels in neuron-rich regions close to neuron-satellite complexes. This absence may, in part, reflect the relatively low number of vessels examined at the ultrastructural level. However, even in mice, fenestrations are exceedingly rare, occuring only in 0.06% of the endothelial lining ^19^. Consequently, 99.9% of vessels do not contain fenestrations, indicating that fenestrations are unlikely substantial contributors to vascular permeability in DRGs.

As an alternative interpretation, PLVAP in human DRG might be associated with caveolae rather than fenestrations. In the present study, caveolae-like membrane structures were detected in vessels adjacent to neuron-satellite glia complexes (Figs. 6&7). Caveolae are particularly abundant in vascular endothelia, where they play key roles in endocytosis and transcytosis to transporting macromolecules and to maintaining tissue homeostasis. Interestingly, an ultrastructural and live-cell imaging study of lung tissue supports the involvement of caveolae in transendothelial transport, showing that caveolae can rapidly transport molecules across the endothelium ^46^. Our observations support the presence of caveolae in human DRG endothelial cells, consistent with previous studies in mouse DRGs reporting abundant caveolae-like structures in endothelial cells ^19^.

Capillaries are essential for the transport of molecules between blood and tissue; however, the precise pathway by which oxygen, amino acids and other molecules reach sensory neurons within the DRG remains unclear. Early ultrastructural studies in rat DRG ^35^ described endoneurial clefts (Endoneuralspalten) containing small aggregations of collagen fibres adjacent to capillaries and extending towards neuron-satellite glia complexes. In the present study we found a similar arrangement of spaces between cell extensions in the endoneurial space. These fluid-filled spaces within the endoneural compartment may allow passage of solutes, proteins, immune cells and fluids, and provide a conduit for the transport of molecules including the tracer substances used in early studies ^10, 12, 17, 18, 47^ to reach the neuron-satellite glia complex. These findings suggest that the spaces identified between cellular extensions within the endoneurial compartment of the human DRG may function as low-resistance conduits that facilitate the distribution of molecules from the vasculature to neuron-satellite complexes, complementing transcellular mechanisms such as caveolae-mediated transcytosis. A comparable role for collagen-rich perivascular and interstitial compartments has been proposed in the central nervous system, where such spaces form continuous pathways that permit solutes to move within the parenchyma at rates far exceeding those achievable by diffusion alone, implicating a convective rather than purely diffusive mechanism of transport ^48^. In peripheral nerves, this principle is supported by direct physiological evidence where endoneurial fluid exists under a positive hydrostatic pressure with a proximo-distal gradient, generating a convective flow of interstitial fluid along the nerve fascicle that is thought to underlie homeostatic regulation of the endoneurial microenvironment ^49, 50^. Within the DRG, the considerable distances separating capillaries from the perikarya of sensory neurons, combined with the unusually high metabolic demand of these large cells, would similarly favour a convective mechanism over passive diffusion to ensure timely nutrient delivery and clearance of metabolic by-products. The rapid appearance of intravenously administered tracers in the perivascular and endoneurial spaces of DRG within minutes of injection, as reported in early studies ^10, 12, 17, 18, 47^, is consistent with such a convective process and is difficult to reconcile with diffusion-limited transport alone. We therefore propose that the endoneurial clefts identified in the present study, and originally described by Andres ^35^, represent the structural correlate of a bulk-flow transport pathway, in which solutes crossing the capillary endothelium via caveolae-mediated transcytosis are subsequently redistributed through the collagen-fibre-supported interstitial spaces to reach neuron-satellite complexes. Direct functional confirmation of this hypothesis, for example through measurement of endoneurial fluid pressure or pulsatility-linked tracer flux in human DRG, remains an important objective for future investigation.

## 7. Acknowledgements

We acknowledge Yeunhee Kim, Manager of UTD Genome Center for technical support with library prep for RNA-seq. The authors thank Anna Cervantes, Geoffrey Funk, and Peter Horton at the Southwest Transplant Alliance. The authors are grateful to the organ donors and their families for their gift. This work was supported by NIH grant U19NS130608 to TJP and The Hospital Research Foundation Pain Management Grant C-PJ-009-Pain-2021 to DM.

## Notes

### Competing Interest Statement

Author TJ Price - Co-founder and equity holder of 4E Therapeutics a subsidiary of Eli Lilly, Nerveli, PARMedics, NuvoNuro, and Ted and Gregs. Grants from Dolinnov, Maxion, Abbvie, GSK, Eli Lilly, Septerna, Evommune, Department of Defense USA, and National Institutes of Health USA. Consulting from Pacira Biosciences, and Maxion.

