## Supplementary figures 1, 2, 3 for "Ultrastructure of blood vessels in the human dorsal root ganglion"

### Supplementary material

Suppl. Fig. 1. Presence of arterioles in human DRG. Double-labelling showed the presence of the marker of smooth muscles, $\alpha$-smooth muscle actin (aSMA, A) in arterioles (arrows in A). Note the large blood vessel outside the ganglion and the autofluorescent lipofuscin in neuronal somata. DAPI-positive nuclei are shown in blue. Vascular profiles containing erythrocytes, a smooth muscle layer and a perivascular space could be identified in toluidin-blue-stained semithin sections (B). Bar = 8 µm. The electron microscopical image (C) shows the large nucleus of a smooth muscle cell and the endothelial lining with a darker nucleus of an endothelial cell. Bar = 4 µm.

Suppl. Fig. 2. Double-labelling immunohistochemistry of human DRG sections. Immuno-reactivity for CLDN5 (A, C) was present in endothelial cells of small blood vessels (arrows), whereas immunoreactivity for OCLN (B, D) was either absent or very weak (double arrowheads). Note the immunoreactivity for OCLN at the border between satellite cells and neuron. Bars = 100 µm.

Suppl. Fig. 3. Electron microscopy of a human DRG. A small blood vessel with a visible nucleus of an endothelial cell (EC) adjacent to a nerve cell (NC) soma that is bordered by a thin layer of a satellite glia cell (SGC) shows multiple layers of basal laminae (arrows in B). Note the dense cell-cell contacts that likely represent tight junctions (double arrowheads in B). Bar in A = 2 µm, bar in B = 1 µm.

Suppl. Fig. 1

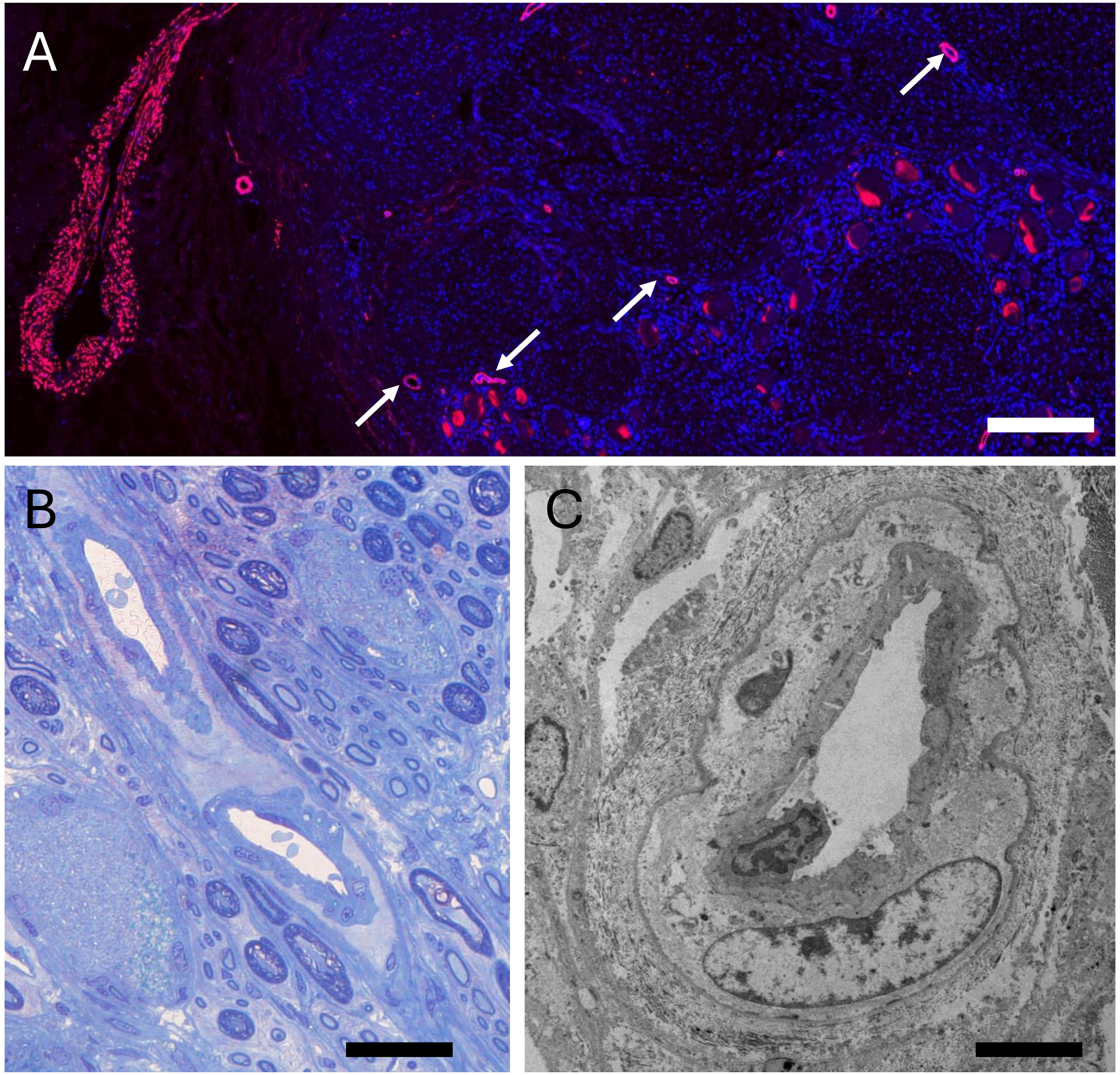

Suppl. Fig. 2

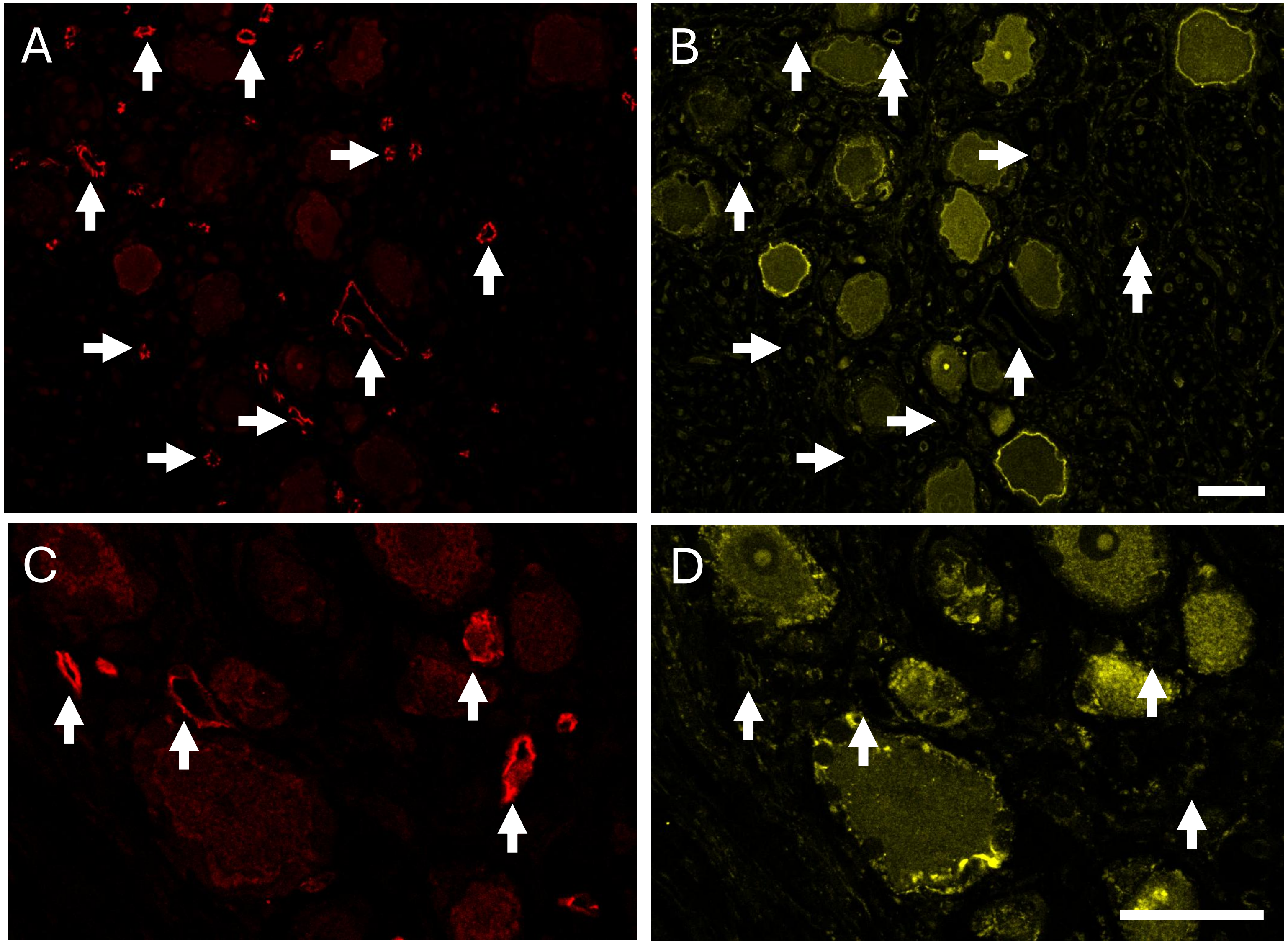

Suppl. Fig. 3

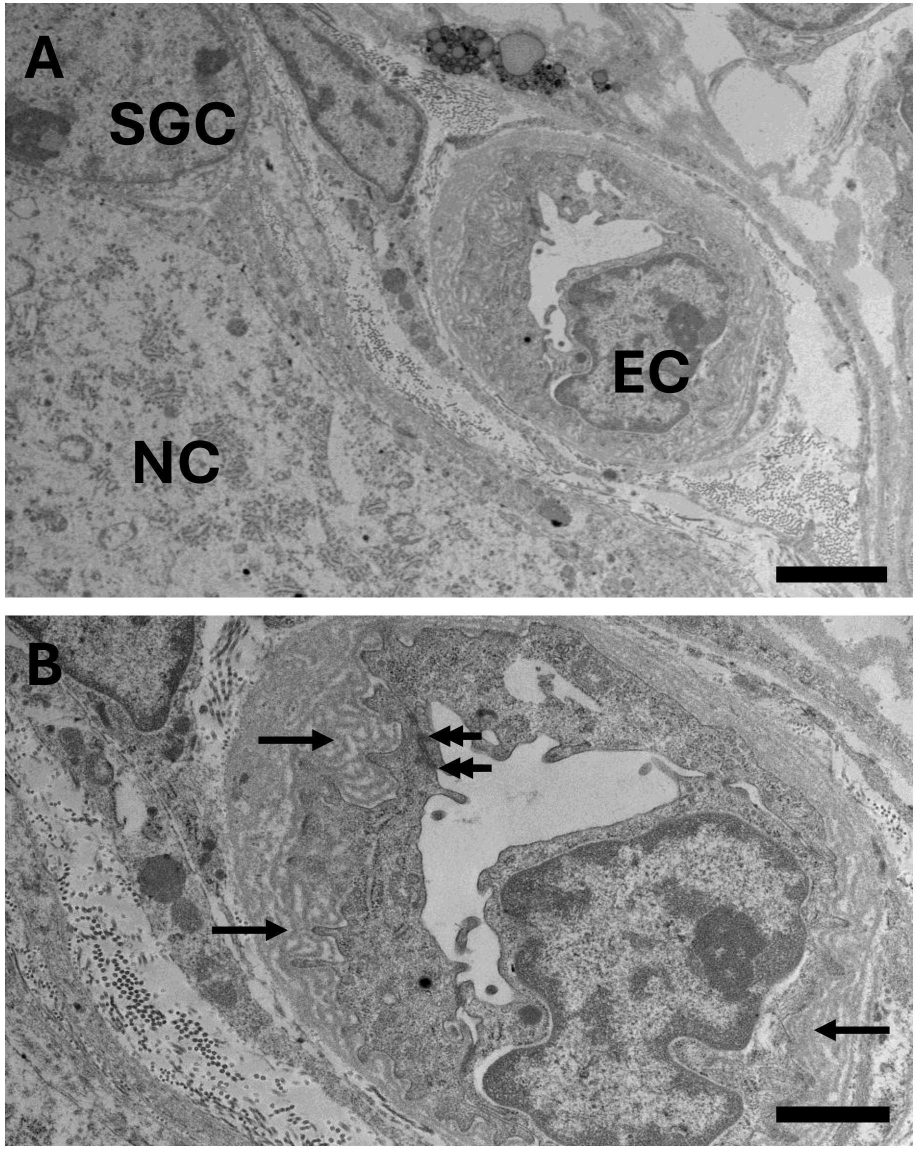
